# Cultivation mode and carbon source govern biochemical composition and mechanical characteristics of mycelium-based biomaterials of *Trametes versicolor*

**DOI:** 10.64898/2026.12.21.775710

**Authors:** Razieh Shafiei-Alavijeh, Annah-Ololade Sangosanya, Elena Rober, Piet Dimitriadis, Rafael Philippini, Joeri F.M. Denayer, Elise Elsacker, Keikhosro Karimi, Eveline Peeters

## Abstract

*Trametes versicolor* is a remarkably versatile production platform for bio-based materials, from pharmaceuticals to sustainable composites. Its unique ability to simultaneously produce bioactive metabolites and mycelial biomass makes it key to the circular bioeconomy. This study investigated how changes in the carbon source and cultivation mode affect the biomass formation, metabolite production, cell-wall composition, and mechanical properties of *T. versicolor*. For this purpose, *T. versicolor* was cultivated using glucose and xylose under submerged (SMF), liquid-state surface (LSSF), and solid-state fermentation (SSF) conditions. Under SMF with 20 g/L xylose, *T. versicolor* produced 9.4 g/L biomass, 3.9 g/L exopolysaccharides (EPS), and 1.7 g/L xylitol after 10 days. Under glucose-based SMF, biomass and ethanol reached 6.43 g/L and 4.8 g/L, respectively, while EPS reached a maximum of 1.4 g/L. Compared to liquid-state systems, SSF resulted in approximately a two-fold increase in biomass production and led to a 1.5- to 1.8-fold increase in alkali-insoluble material (AIM) content. The highest tensile strength (1.43 MPa with 25.09% elongation) was achieved under SSF with xylose. Overall, this study demonstrates that strategic manipulation of carbon source and cultivation mode enables tailored biochemical composition, structural organization, metabolite profiles, and mechanical properties of *T. versicolor* biomass for targeted biotechnological applications.

## 1. Introduction

*Trametes versicolor* is an important and well-known basidiomycete of the family *Polyporaceae*, which has been investigated for its potential in biotechnological and industrial applications as well as in the development of bio-based materials [1-3]. This strain is considered one of the most efficient fungi in breaking down lignin, a complex polymer found in the cell wall of wood, and converting biomass into valuable components [4, 5]. Moreover, *T. versicolor*’s ability to grow on a wide range of lignocellulosic substrates enables cost-effective production and facilitates the valorization of waste streams in the circular bioeconomy process [6].

Secondary metabolites of *T. versicolor*, particularly bioactive polysaccharide Krestin (PSK) and polysaccharopeptide (PSP), have shown significant immunomodulatory and anticancer activities, which make them valuable for pharmaceutical and functional food applications [7, 8]. This species has also exhibited promising potential for the biotechnological production of value-added metabolites, including xylitol [9] and ethanol [10]. Moreover, the mycelial biomass of *T. versicolor* exhibits unique physicochemical properties that have attracted considerable interest for material applications. Its dense and highly branched hyphal network, combined with a cell wall rich in chitin, chitosan, and β-glucans, provides both structural strength and flexibility required for producing sustainable biocomposites [11, 12]. Its applications range from biodegradable packaging and lightweight building panels to acoustic insulation and leather-like materials, where the mycelium’s mechanical properties and biodegradability provide significant benefits [13-15].

The growing demand for these versatile applications necessitates the development of optimized, application-tailored production strategies. Consequently, investigating the environmental and nutritional factors that govern these features is vital for advancing both basic research and industrial implementation.

So far, different cultivation modes, e.g., solid-state fermentation (SSF) [16, 17], submerged fermentation (SMF) [18, 19], and liquid-state surface fermentation (LSSF) [20], have been employed for cultivating *T. versicolor*. These cultivation modes provide distinct physical and physiological environments for fungal cells, which affect nutrient availability, oxygen transfer, and mechanical stress. In SSF, the moisture content is typically maintained at a relatively 40–70% to provide suitable conditions for fungal growth on solid substrates [21]. This method has been widely applied for the biodegradation of lignocellulosic biomass [22], the production of industrial enzymes [23], and the nutritional enrichment of animal feed [24]. On the other hand, in SMF and LSSF modes, fungal growth occurs within a liquid environment. SMF, which involves continuous agitation, promotes dispersed growth of fungal biomass and allows precise control of process parameters such as pH, temperature, and aeration. These characteristics are well-suited for exopolysaccharide (EPS) production due to easier control of process parameters and efficient recovery of extracellular products [25, 26]. LSSF provides a non-agitated environment and creates a natural oxygen gradient for fungal growth, which is particularly beneficial for the synthesis of oxygen-dependent secondary metabolites and extracellular enzymes [27]. Additionally, this static configuration results in the formation of a floating mycelial mat at the air-liquid interface and promotes the development of thicker, more interconnected hyphae compared to SMF [28, 29].

In addition to the cultivation state, the composition of the growth medium, especially the nature of the carbon source, has been identified as a key factor influencing metabolite production by *T. versicolor* [30]. For example, in SSF, the choice of substrate, next to moisture, and inducers has been reported as the main factors in the production of enzymes such as laccase and manganese peroxidase [27]. Simple sugars such as glucose, xylose, fructose, and sucrose have been widely investigated as carbon sources for basidiomycete cultivation, with glucose most commonly reported to support both biomass formation and EPS production in *T. versicolor* [18]. Several studies have shown that changes in carbon source and C:N ratio can significantly alter EPS yield and composition, as well as overall fungal growth performance [31]. Moreover, the production of ethanol and xylitol in the presence of different carbon sources could significantly change [32].

Nevertheless, these investigations have mainly focused on the amount and chemical composition of metabolites, as well as biomass growth, without systematically addressing associated changes in hyphal morphology and mycelial organization of biomass. These structural features are important because they directly affect how the biomass can be used in applications. However, none of these studies link hyphal morphology and cell-wall composition, leaving a major gap in understanding how nutritional and environmental factors shape mycelial structure. It therefore remains unclear how the selective change in the cultivation parameters influences metabolic pathways, mycelial structure, and the final properties of the biomass.

To address this gap, the present study adopts a comparative and systematic approach to examine the effect of carbon source and cultivation state on metabolite production, growth behaviour, hyphal morphology, and cell-wall chemistry in *T. versicolor*, as well as the mechanical properties of the produced mycelium-based material. To this end, an experimental framework constituting five phases was employed: inoculation preparation, fermentation, biomass characterization, metabolite evaluation, and material production, followed by mechanical testing. This section outlines the specific materials, protocols, and analytical techniques utilized in each stage. By clarifying how targeted changes can be used to modulate by-product formation as well as the structural and chemical properties of the mycelium, this work aims to support improved bioproduction strategies and the design of new mycelium-based biomaterials.

## 2. Materials and methods

### 2.1 Fungal strain and inoculum preparation

The macrofungal strain *T. versicolor* SV1 was maintained at 4°C on mushroom complete medium (MCM) containing 10 g/L agar, 20 g/L glucose, 3 g/L peptone, 2 g/L yeast extract, 0.5 g/L MgSO_4_, and 1.2 mM phosphate buffer. The strain was subcultured every 90 days onto fresh medium at 28°C until the plate was completely filled with whitish mycelia and then transferred to 4°C until used in cultivations. The vegetative inoculum was then prepared from a 7-day-old culture of *T. versicolor* grown on a 60 mm Petri plate of agar slant and homogenized in 250 mL of a complete yeast extract medium (CYM) containing: 20 g/L glucose, 3 g /L peptone, 2 g/L yeast extract, 0.5 g/L MgSO_4_, and 1.2 mM phosphate buffer. For homogenization, a stainless steel semi-micro blender cup equipped with a blending base was used with two 5-second pulses at speed 5 and a 5-second pause in between. After that, the blended culture was transferred into a 500 mL Erlenmeyer flask and incubated at 28°C for 24 h. Afterwards, the *T. versicolor* inoculum was separated by centrifugation (4500 rpm, 10 min) the suspension and washing the pellets with distilled water three times for further use.

Additionally, a grain spawn filled with *T. versilor* mycelium (mycelial spawn) was used as an inoculum of solid-state cultivation, where a complex lignocellulose feedstock containing 6% coffee waste, 14% wheat bran, and 80% beech wood was utilized as a carbon source. The spawn was prepared on oat grain soaked in hot water to reach 40–45% moisture content overnight. The soaked grain was packed in 500-g breathable bags, sterilized at 121 °C for 20 min, and inoculated with four 0.5-cm-side pieces of mycelium extended on agar in a laminar flow cabinet. Inoculated bags were incubated at 28 °C until complete colonization.

### 2.2 Fermentation

Three fermentation modes (SSF, SMF, and LSSF) along with 2 different simple carbon sources (glucose, xylose) and one complex lignocellulose feedstock (6% coffee waste, 14% wheat bran, and 80% beech wood) were investigated in this study. Cultivations were prepared in Erlenmeyer flasks and round filter boxes for dynamic and static cultures, respectively. CYM media were used as auxiliary nutrients, and glucose or xylose at a concentration of 20 g/L was added as a carbon sources depending on the assessments. For solid-state cultures, in which glucose and xylose are utilized as the main carbon sources, 1.5% agar was also added to CYM media to mimic the texture of solid cultures. However, in solid-state cultures in which complex lignocellulosic substrate was utilized as a carbon source, the ratio of CYM solution to solid content was maintained at 70:20. All materials were autoclaved before inoculation (121°C, 15 min) to avoid contamination.

An amount of 1.2 g dry weight fungal inoculum (prepared according to the described methodology in **Section 2.1**) was added to each L of culture volume. In solid-state fermentation of lignocellulose feedstock, a mycelial spawn (10% w/w substrate) was added as inoculum. Dynamic fermentations (SMF) were conducted in a shaking incubator at 130 rpm, and static fermentations (SSF and LSSF) were left in a static state, both at 28°C for 14 days. For each fermentation state, a CYM medium without any carbon sources was prepared and left next to the others to examine the effect of auxiliary nutrients in producing fungal biomass.

### 2.3 Growth and metabolite analysis

The weight of produced biomass and sugar consumption were monitored over time. The production of ethanol, xylitol, and EPS was measured throughout the cultivation period. In liquid-state cultures, 1 mL of sample was taken from the culture medium at different time intervals (0, 3, 5, 7, 10, and 14 days) and analyzed with high-performance liquid chromatography (HPLC; Agilent technology) to screen the amount of remaining sugar and produced metabolites like ethanol or xylitol. The analysis was performed using a Bio-Rad Aminex HPX-87H column maintained at 65°C, with 5 mM H_2_SO_4_ as the eluent at a flow rate of 0.6 mL/min and a total run time of 30 min. Also, the produced biomass was harvested by using a vacuum filter, washed with distilled water, dried by lyophilization, and then weighed by an analytical balance.

EPS were quantified according to the method described by Angelova et al. [18]. Briefly, the culture broth was frozen at −20 °C overnight and subsequently thawed at room temperature. The resulting precipitate was separated by centrifugation (4500 × g, 20 min, 5°C). The collected crude EPS were then dried using a lyophilizer (PolEco, Poznań, Poland), and their dry weight was recorded.

In SSF, where glucose and xylose were solidified using agar, culture screening was conducted over 14 days, while lignocellulosic SSF was evaluated after 30 days. To measure the concentration of remaining polymeric sugars in spent lignocellulose fibres, first, the fungal biomass was scraped from the lignocellulosic surface, and then, the spent lignocellulose substrate was treated with ethanol through Soxhlet extraction to remove all proteins and impurities of mycelial roots from the substrate. Afterwards, the substrate was dried, and its composition was measured through the method described by the National Renewable Energy Laboratory (NREL) [33]. For solid-state cultures, these screenings were performed on the last day of fermentation (day 30). Each experiment was done in duplicate.

### 2.4 Structural composition analysis of biomass

The structural part of fungal biomass, like chitin and chitosan, was characterized according to the described method by Zamani et al [34]. In summary, the dried fungal biomass was first hydrolyzed with NaOH 0.5 M at 121°C for 20 min. After completing hydrolysis, biomass was separated by centrifugation (4300 rpm, 10 min) and neutralized with hot water. Then, it was dried, and its weight was recorded as alkali-insoluble material (AIM). This AIM was then used in calculating the chitin and chitosan yield in each biomass. In the next step, each AIM was hydrolyzed in two steps with H_2_SO_4_ to turn chitin and chitosan polymers into their corresponding monomeric sugars, N-acetyl glucosamine (GlcNAc) and glucosamine (GlcN), respectively. Then, both mentioned monomers were transformed into 2,5-anhydromannose with NaNO_2_. The concentration of 2,5-anhydromannose was measured by HPLC with an RI detector and an ion exchange Aminex column (HPX-87H, Bio-Rad, Richmond, CA) at 60°C, while 5 mM sulfuric acid was used as an eluent at 0.6 mL/min. The concentration of acetic acid in cold sulfuric acid hydrolysate was measured concomitantly by HPLC and UV detector as the content of GlcNAc.

### 2.5 Microscopy analysis

To observe the hyphae structure of mycelium, the samples were investigated with an Eclipse Ti2 inverted epi-fluorescence microscope (Nikon, Tokyo, Japan). To make mycelium slices of 50 µm, a VT1000S vibratom (Leica Biosystems, Nussloch, Germany) was used. Additionally, one piece of approximately 0.2 cm thickness and 0.7 cm width was excised from the mycelium pellets and mycelium mat, and SEM imaging was performed using a JEOL JSM-6610LV microscope equipped with the Oxford X-max detector (Jeol Ltd., Tokyo, Japan). The images were analyzed using Aztec software (Oxford Instruments, Germany).

### 2.6 Preparation of biomass films for mechanical analysis

To evaluate the mechanical properties of biomass obtained from different cultivation methods, the dried biomass from dynamic cultures was first crushed and then suspended in deionized water (9–10 g/L). The resulting suspension was filtered using a papermaking mesh and processed via a casting method to remove excess water. The samples were subsequently dried in an oven at 50 °C for 4 h; however, the films were still not completely dry. Glycerol was then applied as a plasticizer, and the films were further dried and consolidated using a hot press at 70 °C for 4 min. A similar procedure was followed for the mycelial mats obtained from static cultures (SSF and LSSF).

Additionally, to evaluate the mechanical properties of the mycelial mat itself, the harvested mats were immersed in water, treated with glycerol, and then fully dried under a hot press. Finally, according to ISO 9073-3:2023, dog-bone-shaped specimens (**Supplementary Figure S1**) were prepared using a laser cutter (Glowforge Plus, Glowforge, WA, USA) at a speed of 250 and a power of 60%–65%. Then, their tensile strength and elongation at break were measured by a Dynamic Mechanical Analyser (DMA Q800, TA Instruments, DE, USA). The final stress value measured before fracture was taken as the ultimate tensile strength (UTS), and the corresponding strain at fracture was defined as the ultimate elongation at break.

### 2.7 Statistical analysis

All experiments were performed in 2 replicates, and the values were expressed as mean ± SD. Statistical significance was detected by analysis of variance (ANOVA, Tukey’s test; a value of p < 0.05 indicated a statistical difference.

## 3. Results and discussion

### 3.1 Effect of cultivation mode on growth, carbon utilization, and metabolite production

**Figure 1** shows the macroscopic appearance of *T. versicolor* biomass obtained under different cultivation states, including static and dynamic cultures. In contrast to dynamic cultures, in which biomass grew in the form of pellets, static cultures resulted in biomass formation at the air–liquid interface. In solid-state cultures where lignocellulosic feedstock was used as a carbon source, biomass was fully integrated with the solid matrix, exhibiting vertical penetration and the formation of a three-dimensional, highly interconnected mycelial structure.

**Figure 1.**
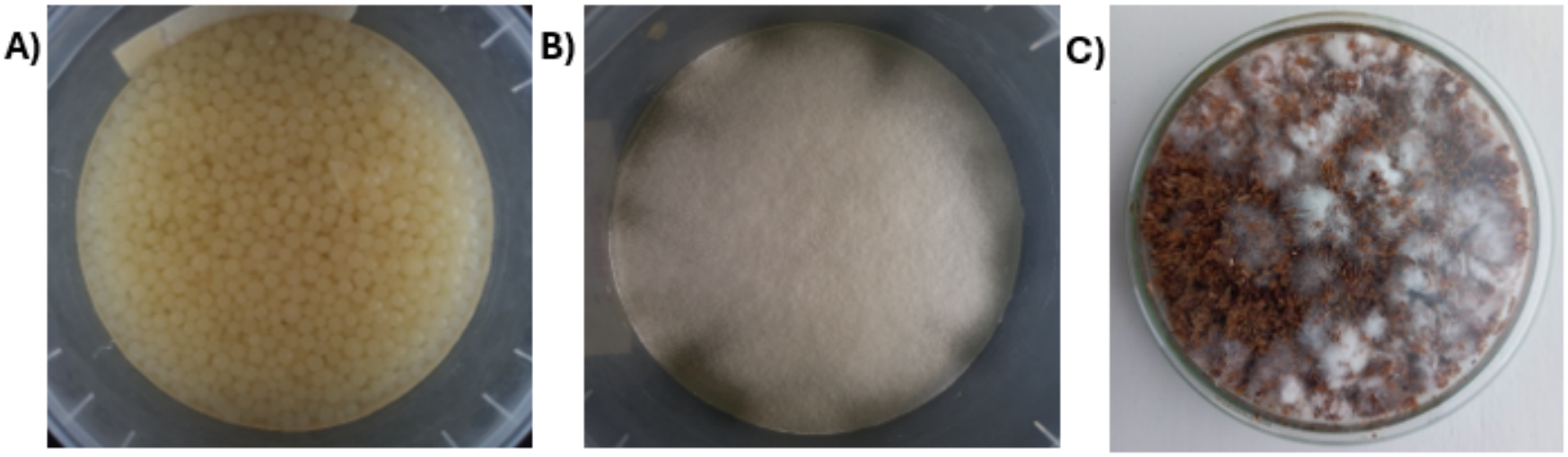
Macroscopic images of biomass obtained from (A) submerged fermentation (SMF), (B) liquid surface fermentation (LSSF), and (C) solid state fermentation (SSF).

The results of sugar consumption (g/L) and biomass/ metabolites production (g/ L) over the fermentation period were monitored and summarized in **Figure 2**. Sugar consumption was clearly different under dynamic and static conditions. Under dynamic conditions (**Figure 2A** and **2B**), glucose was consumed faster than xylose. The glucose concentration decreased from about 20 g/L to below 5 g/L within 7 days, while a similar decrease for xylose occurred later, around day 10. In static conditions (**Figures 2C** and **2D**), the consumption rates of both sugars were lower than those observed under dynamic conditions. For instance, after 10 days of cultivation, 2.7 g/L glucose and 5.6 g/L xylose remained in the culture medium. This behavior can be explained by the common preference of fungi for glucose over xylose. Glucose can directly enter glycolysis, while xylose needs to be converted through the pentose phosphate pathway (PPP), which makes its utilization slower. This phenomenon has been widely reported for many fungal systems [35].

**Figure 2.**
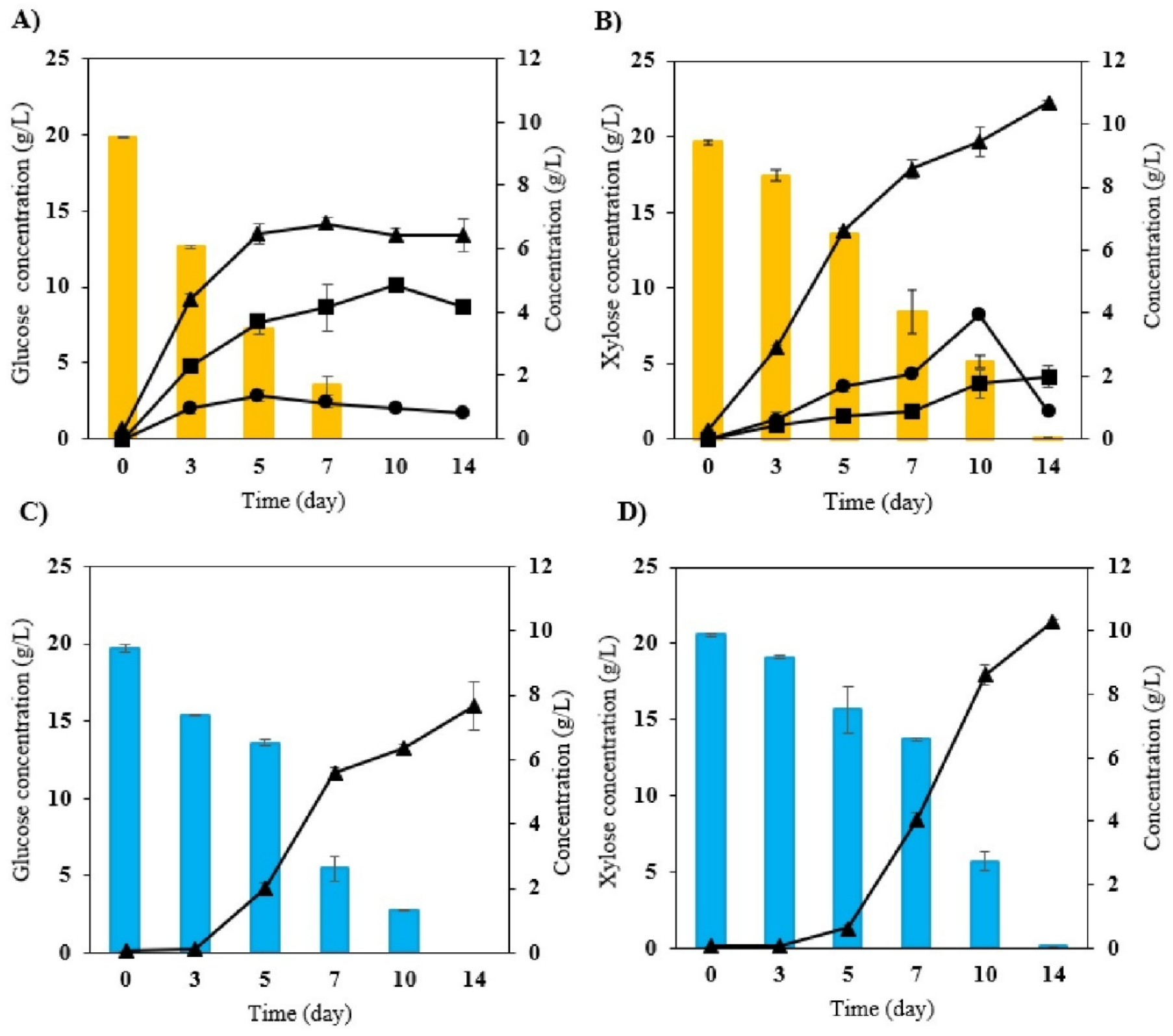
Change in concentration (g/L) of sugars, biomass (▲), EPS (●), ethanol (■), and xylitol (■) in dynamic (yellow bars) and static (blue bars) states.

Under dynamic conditions (**Figures 2A** and **2B**), sugar consumption led not only to biomass formation but also to the gradual production of metabolites such as EPS, ethanol, and xylitol. Glucose was converted to ethanol through glycolysis, and ethanol concentration increased over time, reaching a maximum of 4.8 g/L around day 10, followed by a slight decrease on day 14 (**Figure 2A**). In the case of xylose, metabolism mainly occured through the PPP, where xylitol is formed as an intermediate. Accordingly, xylitol accumulation was observed at a maximum concentration of 2.0 g/L on day 14. However, its concentration remained lower than that of ethanol, reflecting its role as a metabolic intermediate rather than a primary end-product [36]. Additionally, cofactor imbalance (NADPH/NAD^+^) and partial re-assimilation of xylitol may further limit its accumulation [37].

EPS production showed a distinct trend and was higher in the presence of xylose (**Figure 2B**) compared to glucose (**Figure 2A**). For instance, in the glucose medium, EPS concentration reached a maximum of 1.4 g/L on day 5, whereas in the xylose medium, it increased to 3.95 g/L after 10 days. This suggests that a greater portion of carbon may be directed toward EPS formation when xylose is used as the carbon source [38]. Following xylose depletion, EPS concentration decreased sharply to about 1 g/L by day 14, which may indicate its degradation and subsequent utilization by *T. versicolor* for biomass production. In contrast, under glucose-based conditions where ethanol is produced, both biomass formation and EPS accumulation were lower. This may be related to the inhibitory effects of ethanol on microbial growth and metabolic activity.

Under static conditions (**Figures 2C** and **2D**), although sugar consumption was slower, relatively higher biomass formation was observed in comparison with dynamic cultures. For example, the concentration of biomass reached 7.26 g/L and 10.26 g/L in the presence of glucose and xylose, respectively, after 14 days. This may be due to reduced hydrodynamic shear, which promoted the formation of surface mycelial mats at the air–liquid interface, where oxygen was readily available. This morphology favored structural biomass accumulation over dispersed pellet growth. On the other hand, dynamic conditions improve mixing and mass transfer, which can increase metabolite production and consequently lead to a distribution of carbon between metabolite production and biomass formation [39].

In the case of SSF, the consumption rates of cellulose, hemicellulose, and lignin were evaluated over a period of 30 days. As shown in **Table 1**, within one month, *T. versicolor* degraded approximately 45% of lignin and about 13% of cellulose. This preference of *T. versicolor* for lignin over hemicellulose and cellulose has also been reported in previous studies [40]. The extent of delignification observed in this study was higher than that typically reported for *T. versicolor* within a similar time period [17]. This was expected, as the lignocellulosic feedstock consisted of a mixture of beechwood, wheat bran, and coffee waste. In particular, the presence of coffee waste, which contains phenolic compounds, has stimulated the production of ligninolytic enzymes, thereby enhancing lignin degradation [41]. As a result, approximately 45% lignin removal was achieved, confirming the strong ligninolytic capability of *T. versicolor* under SSF conditions.

**Table 1.** Composition of lignocellulosic feedstock before and after treatment by *T. versicolor* over 30 days of solid-state fermentation (SSF).

| **Sample** | **Weight of sample (g)** | **Composition (%)** |  |  | **Composition (g)** |  |  |
|  |  | **Cellulose** | **Hemicellulose** | **Lignin** | **Cellulose** | **Hemicellulose** | **Lignin** |
|---|---|---|---|---|---|---|---|
| Before treatment | 10.0 | 45 | 20 | 22 | 4.5 | 2 | 2.2 |
| After treatment | 8.7 | 45 | 40 | 14 | 3.9 | 3.5<sup>*</sup> | 1.2 |

<sup>\*</sup>The apparent increase in hemicellulose content after SSF reflects relative enrichment after lignin removal and dry matter loss, not *de novo* hemicellulose formation.

The observed cellulose reduction (∼13%) indicates that, in addition to lignin degradation, some cellulolytic activity also occurred. This may be attributed to improved substrate accessibility following lignin removal [42], as well as co-metabolic effects induced by the presence of readily available nutrients in wheat bran [43]. The higher apparent consumption of cellulose compared to hemicellulose can be explained by the complex composition of the substrate. Wheat bran is rich in hemicellulose, which likely contributed to its persistence during the process. The apparent increase in hemicellulose is due to relative enrichment caused by lignin removal and dry matter loss, rather than true hemicellulose formation [44].

As described in **Section 3.1**, under SSF conditions, fungal hyphae grew both on the surface and within the depth of the solid substrate. Therefore, complete separation of the biomass embedded within the substrate was not feasible.

### 3.2 Structural adaptation of the cell wall to cultivation environment

The composition of fungal biomass obtained under different cultivation conditions and carbon sources is summarized in **Table 2**. As shown, biomass yield varied significantly depending on both the cultivation mode and the carbon source. In submerged cultures, a higher biomass yield was observed in the presence of xylose (0.53 g/g sugar) compared to glucose (0.32 g/g sugar), indicating more efficient utilization of xylose under dynamic conditions. A similar trend was observed in static surface cultures, although the differences were less pronounced.

**Table 2.**
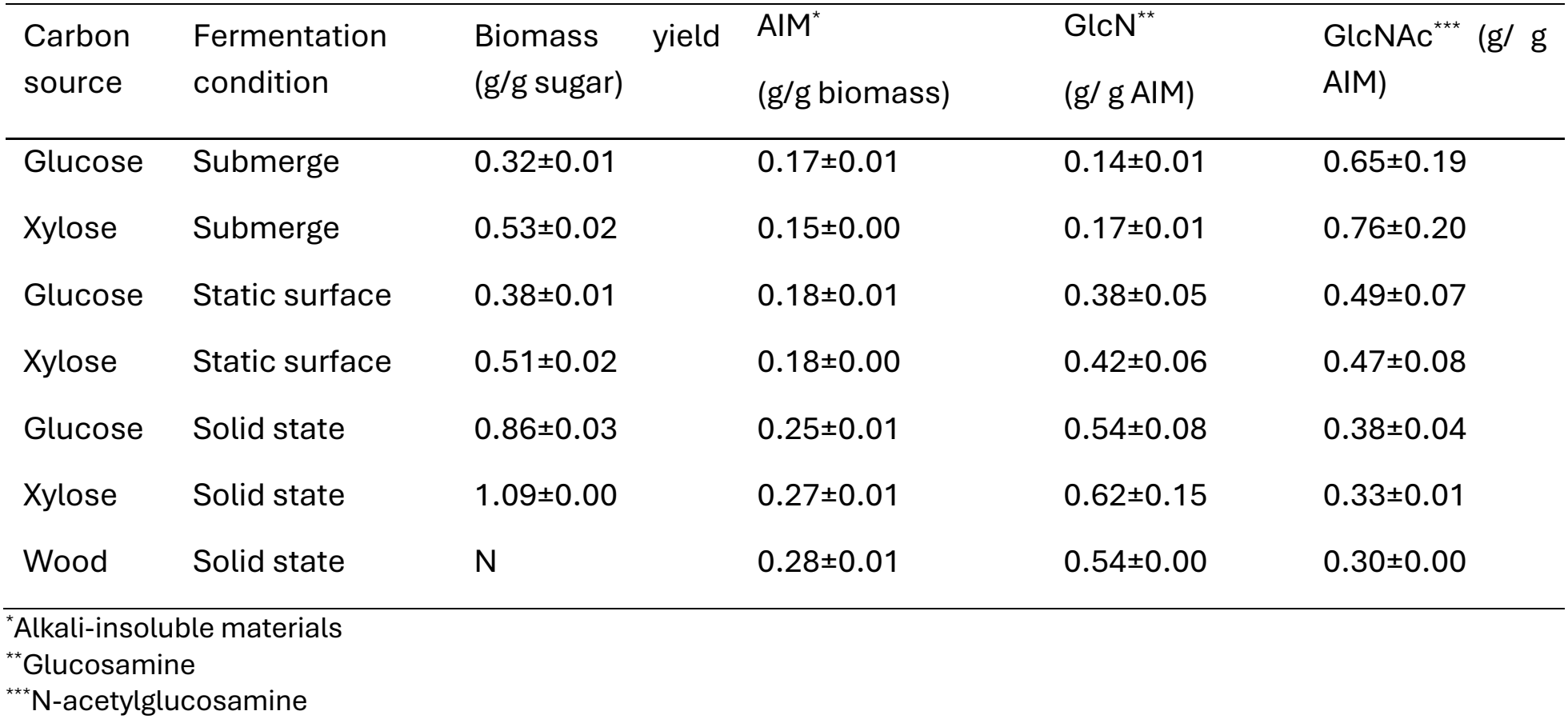
Biomass yield and the structural composition of fungal cell wall of *T. versicolor* in different cultivation states.

In contrast, the highest biomass yields were obtained under SSF, reaching 0.86 and 1.09 g/g sugar for glucose and xylose, respectively. This enhanced biomass production under SSF may be attributed to conditions that more closely resemble the natural habitat of *T. versicolor*, including low water activity and direct contact with the solid substrate, which support efficient fungal colonization and growth. However, it should be noted that the presence of agar used for solidification may have affected biomass yield estimations, as calculations were based exclusively on initial sugar concentrations, assuming the medium acted as an inert matrix. The AIM, representing structural cell wall components such as chitin and chitosan, also varied with cultivation conditions [34]. The highest AIM content was observed in SSF systems (0.25–0.28 g/g biomass), whereas lower values (∼0.15–0.18 g/g biomass) were recorded for SMF and LSSF cultures. This indicates a higher proportion of structural biomass in SSF, likely due to limited water availability and increased mechanical interaction with the substrate [45].

Glucosamine (GlcN), used as an indicator of chitosan content, showed a clear dependence on cultivation conditions [34]. In submerged cultures, GlcN content remained relatively low (0.14– 0.17 g/g AIM), while significantly higher values were observed in static surface (0.38–0.42 g/g AIM) and SSF systems (0.54–0.62 g/g AIM). Among all conditions, the highest GlcN content was obtained in SSF in the presence of xylose (0.62 g/g AIM), suggesting a higher relative contribution of deacetylated chitin/chitosan-like components in the alkali-insoluble fraction.

The lower chitosan content in submerged cultures can be attributed to hydrodynamic shear stress, which promotes rapid growth and EPS-mediated protection rather than strengthening of the cell wall [46]. In contrast, static and SSF conditions provide a more stable environment that allows hyphal maturation and promotes chitin deacetylation, leading to increased chitosan content and a denser mycelial structure [47, 48]. In SSF, low water activity and continuous physical contact with the substrate further enhance structural adaptation, resulting in thicker cell walls and higher chitosan levels.

N-acetylglucosamine (GlcNAc), representing chitin content, showed an opposite trend. Higher values were observed in submerged cultures (0.65–0.76 g/g AIM), while lower amounts were measured in static and SSF conditions (0.30–0.49 g/g AIM). This suggests that submerged conditions favor chitin-rich cell walls, whereas static and SSF conditions promote deacetylation of chitin to chitosan [49].

Overall, these results demonstrate that cultivation conditions strongly influence not only biomass yield but also the structural composition of fungal cell walls. While submerged cultures favor rapid growth and chitin-rich biomass, LSSF and SSF systems promote structural reinforcement and chitosan accumulation, particularly in the presence of xylose.

### 3.3 Hyphal differentiation and mycelial architecture under SMF, LSSF, and SSF conditions

Three types of hyphae have been reported for *T. versicolor*: (i) generative hyphae, which are branched, septate, and possess clamp connections; (ii) skeletal hyphae, which are thick-walled, long, and unbranched; and (iii) binding (ligative) hyphae, which are highly branched and contribute to structural integrity [50]. The microscopic observations of hyphal structures obtained under different cultivation conditions are presented in **Figures 3** and **4**. In submerged (agitated) cultures, fungal growth resulted in pellet formation (**Figure 3A**). The overall morphology of glucose- and xylose-derived pellets was similar, although xylose-grown pellets appeared less dense, as further confirmed by SEM analysis (**Figure 4B**). The pellets exhibited a typical structure with a dense outer layer and a looser inner core, with outward-projecting hyphae (**Figure 3B**). These projecting hyphae were identified as generative hyphae, based on the presence of septa, clamp connections, and thin cell walls (**Figure 3C**).

**Figure 3.**
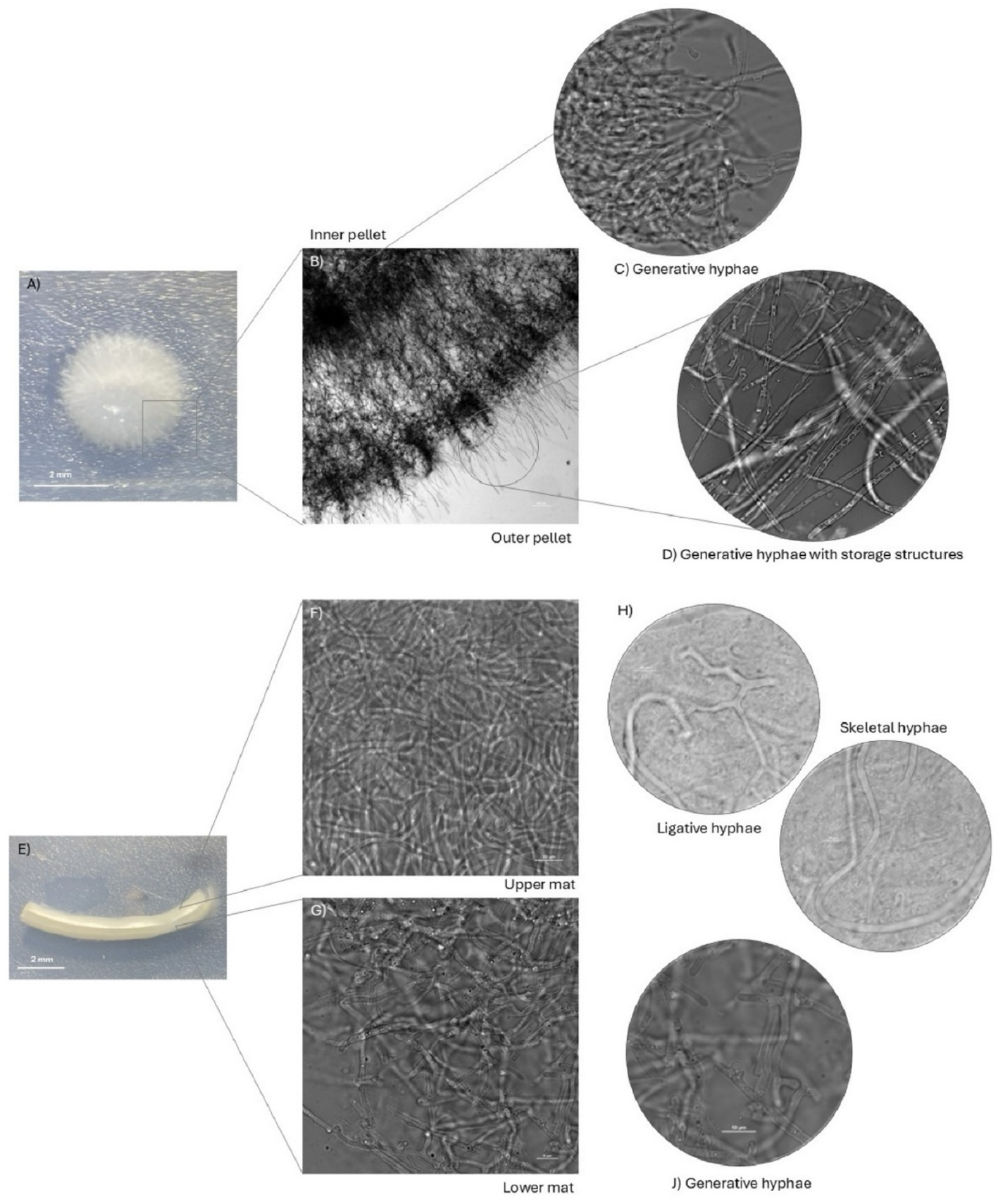
Microscopic observation of biomass obtained from SMF (**A-D**) and LSSF and SSF systems (**E-J**).

**Figure 4.**
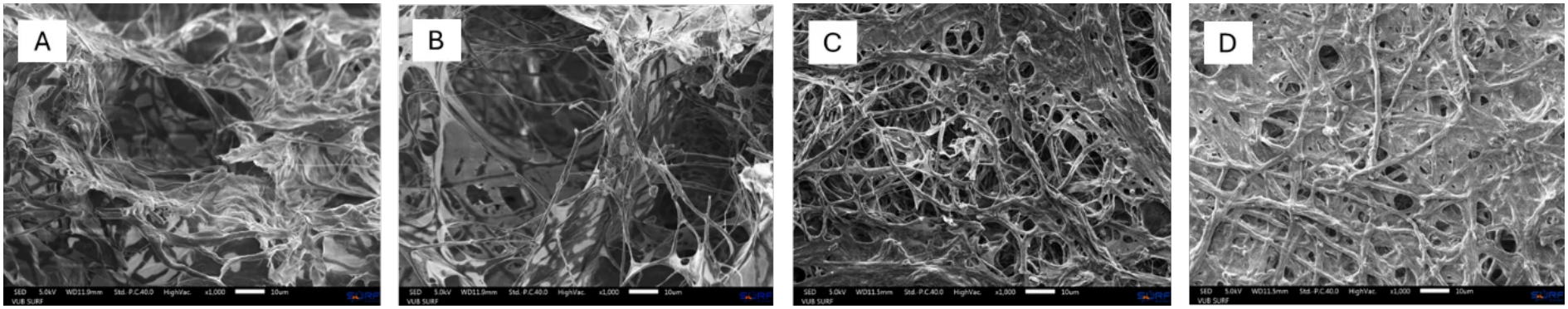
Scanning electron microscopy images of biomass obtained from SMF in the presence of glucose (**A**) and xylose (**B**), and from LSSF in the presence of glucose (**C**) and xylose (**D**).

Both inner and outer regions of the pellets contained hyphae with numerous inclusion bodies. Notably, the outer hyphae exhibited large intracellular structures, which, based on the literature [51], were interpreted as lipid storage bodies. This feature was more pronounced in xylose-grown pellets (**Figure 3D**). Importantly, no skeletal or ligative hyphae were observed in pellet structures, indicating that hyphal differentiation remained limited under submerged conditions.

In contrast, static cultures (LSSF and SSF) resulted in the formation of mycelial mats (**Figure 3E**), which displayed a more complex and differentiated hyphal network. All three hyphal types (generative, skeletal, and ligative) were observed in these structures. A clear spatial organization was evident: the lower layer, in contact with the liquid phase, consisted mainly of generative hyphae (**Figure 3G**), whereas the upper layer was composed of a dense network of skeletal and ligative hyphae along with generative hyphae (**Figures 3F, H**, and **J**). Compared to pellets, the mycelial mats exhibited a significantly denser and more interconnected structure.

SEM analysis (**Figure 4**) further confirmed these morphological differences. SMF cultures (**Figure 4A** and **4B**) formed irregular, porous, and loosely packed structures, whereas static surface (SSF and LSSF) cultures (**Figure 4C** and **4D**) developed dense, interwoven mycelial networks. Among all conditions, xylose-based static cultures (**Figure 4D**) showed the highest degree of compactness and structural integrity.

These differences in hyphal morphology can be primarily attributed to the presence or absence of agitation. In submerged cultures, continuous agitation imposes hydrodynamic shear stress, which promotes active apical growth and branching of generative hyphae while suppressing their differentiation into more rigid skeletal and ligative forms [52]. In contrast, static conditions provide a mechanically stable environment that allows hyphal maturation and differentiation, leading to the formation of structurally reinforced mycelial networks.

The observed structural differences are also closely linked to EPS production. Submerged cultures, which showed higher EPS levels, exhibited more dispersed and less compact mycelial structures. EPS likely acts as a protective and hydrating matrix under shear stress, increasing inter-hyphal spacing and preventing dense packing [53, 54]. Conversely, static cultures produced lower amounts of EPS and developed more compact and cohesive biomass. Under these conditions, reduced mechanical stress diminishes the need for EPS-mediated protection and instead favors structural reinforcement through hyphal differentiation.

Overall, these findings indicate that *T. versicolor* adopts two distinct adaptive strategies depending on cultivation conditions: EPS-mediated protection under dynamic conditions and structural densification through hyphal differentiation under static conditions.

### 3.4 Mechanical properties and structure–property relationships

To evaluate how the structural composition of fungal biomass influences the mechanical properties of the resulting materials, selected biomass samples were subjected to tensile testing, including tensile strength and elongation at break (**Figure 5**). For biomass obtained from SSF and LSSF, where intact mycelial mats could be separated without disrupting their structure, tensile properties were measured directly on the grown films (mycelial mats). In contrast, for the biomass obtained from SMF, reconstituted films were prepared (**Section 2.7**) to enable mechanical testing. To assess the influence of the film-forming process and isolate the effect of structural composition, similar reconstitution was also performed on mycelial mats obtained from static cultures.

**Figure 5.**
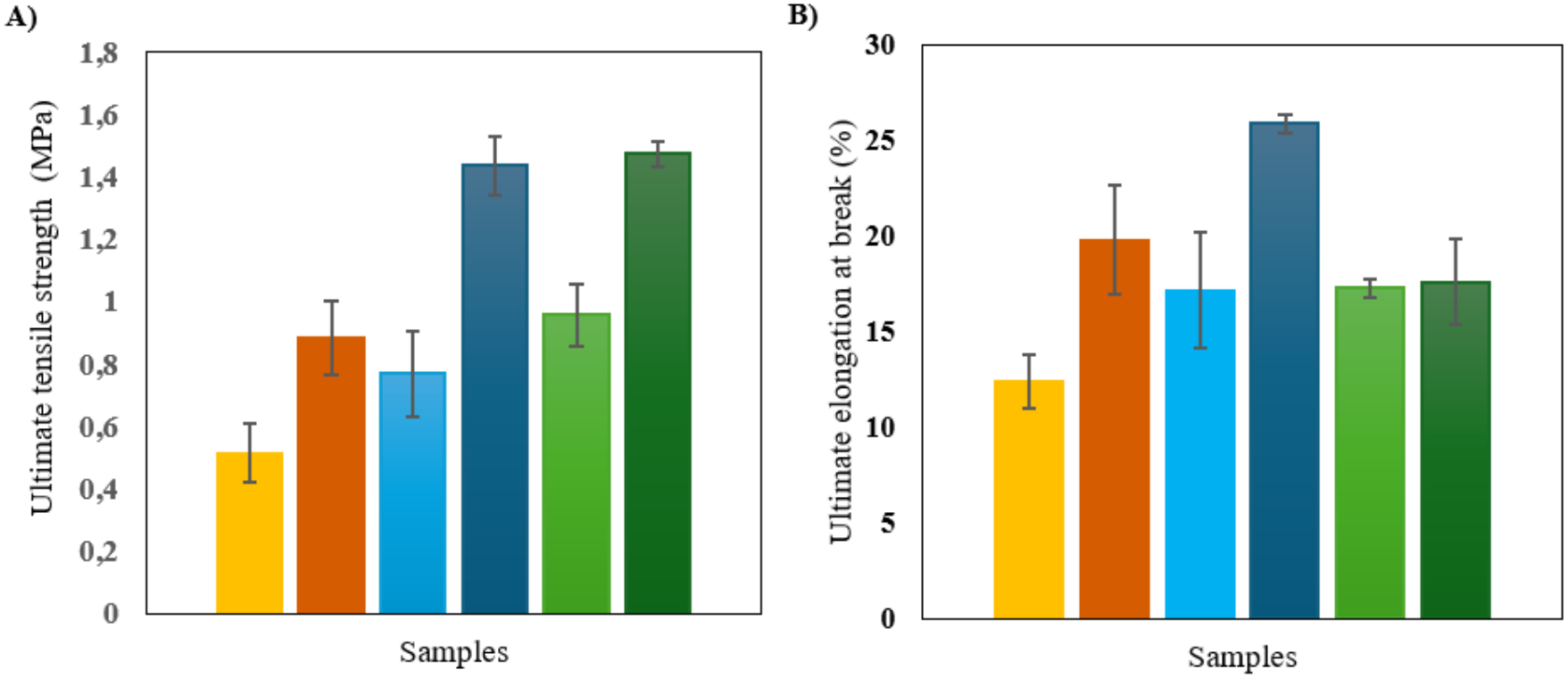
Comparison of ultimate tensile strength (A) and ultimate elongation at break (B) of grown film produced under LSSF in the presence of glucose (yellow) and xylose (orange); grown film produced under SSF in presence of glucose (light blue) and xylose (dark blue); reconstituted film prepared from biomass obtained from SMF (light green) and LSSF (dark green) cultures with glucose as the carbon source.

As shown in **Figure 5**, significant differences in mechanical properties were observed between the samples (p < 0.05). Substituting glucose with xylose as the carbon source yielded a significant improvement in the mechanical properties of the samples. For instance, the tensile strength of mats grown in LSSF increased from 0.51 MPa (with glucose) to 0.88 MPa (with xylose). Similarly, for mats obtained via SSF, this property increased from 0.76 MPa to 1.4 MPa in the presence of glucose and xylose, respectively. This is the highest value recorded across all conditions. As shown in **Table 2**, the AIM content remained nearly constant between conditions (SSF: 0.25–0.27 g/g biomass ; LSF: 0.18 g/g biomass in both cases), indicating that the improved mechanical performance is not attributable to changes in overall cell wall composition. Specifically, SEM analysis (**Figure 4**) revealed that the glucose-based medium resulted in a loose network with numerous surface voids (**Figure 4C**). In contrast, the xylose-based medium promoted a more compact mycelial morphology, producing significantly denser, closely packed hyphae with fewer voids (**Figure 4D**), which effectively reinforced the overall structure.

Additionally, based on the derived tensile strength (**Figure 5A**) and the data presented in **Table 2**, higher AIM content was consistently associated with increased tensile strength. For example, changing the cultivation conditions from liquid states (SMF and LSSF) to solid state (SSF) resulted in a significant increase in AIM content (approximately 1.5-fold). This increase in structural components under SSF conditions corresponded to a notable improvement in tensile strength, rising from approximately 0.5–0.8 MPa in LSSF to 0.7–1.4 MPa in SSF for glucose and xylose, respectively. A similar trend was observed for elongation at break. These results demonstrate that AIM content played a dominant role in determining material strength. This phenomenon can be attributed to the fungus’s adaptive response to desiccation stress; in low-moisture environments, it prioritizes the synthesis of protective compounds to shield its hyphae [55-57]. In contrast, in a static liquid medium, the lack of mechanical or osmotic pressure removes the necessity for such metabolic investment. Consequently, the organism redirects carbon and energy away from structural reinforcement, resulting in a material with significantly lower mechanical strength.

Reconstitution leads to closer packing and better alignment of fibrous structures, resulting in more compact and mechanically stable materials [58]. This behavior aligns with previous studies on bio-based films, where structural reorganization consistently improved tensile properties [59-61]. In this study, the effect is evident in pellet-derived films, which exhibited an approximately 1.8-fold increase in tensile strength compared to grown LSSF mats. When mycelial mats were reconstituted into films, an even greater increase (∼2.8-fold) was achieved. Conversely, the reconstitution process exerted a negligible impact on elongation at break. This decoupled effect on tensile strength and elongation has been previously reported in processed biomaterials [62, 63]; it can be attributed to the homogenization of fiber lengths during blending, which establishes a uniform deformation mechanism across the samples while eliminating major structural defects. Overall, while processing conditions influence tensile strength through structural densification, the intrinsic composition of fungal biomass, particularly AIM content, plays a key role in defining mechanical performance.

## 4. Conclusion

This research demonstrates the potential to tailor the properties of *T. versicolor* biomass through strategic adjustments to carbon sources and cultivation conditions. Specifically, the study reveals that while cultivation states strongly influence the structural composition of the biomass, the carbon source primarily shifts metabolic pathways, thereby fundamentally changing metabolite profiles and the overall biomass chemistry. For instance, SSF yielded the most robust structural biomass. Conversely, in liquid-state cultivation, the use of agitation dictated whether carbon was allocated for metabolite synthesis or for building denser structures. Furthermore, varying the carbon source under identical conditions shifted metabolic pathways, resulting in higher yields and enhanced mechanical properties. These insights highlight how modifying cultivation parameters can unleash the inherent potential of the biomass for biomaterial conversion, effectively overcoming the structural and physicochemical limitations of its native state. Crucially, when these tailored cultivation strategies are coupled with post-processing reconstitution, the naturally occurring structural defects and voids within the native mycelial matrix are effectively minimized. This synergistic approach facilitates closer packing and optimal fiber alignment during film formation. Ultimately, these findings suggest that the strategic selection of feedstocks and conditions, complemented by subsequent reconstitution, can optimize process efficiency and customize the final properties of fungal biomaterials. When coupled with post-processing reconstitution, these tailored cultivation strategies minimize structural defects and enable closer fiber packing, further enhancing mechanical performance. Future work should validate these findings at larger scales to investigate scale-up effects and assess the economic viability of xylose-based SSF for commercial biomaterial production.

## Acknoweldgements

This work was funded by Vrije Universiteit Brussel and its Research Council (Strategic Research Program SRP91). It was also funded by the MSCA IMPACT Program at the Vrije Universiteit Brussel (VUB), which is co-funded by the European Union’s Horizon 2020 programme under the Marie Skłodowska-Curie Grant Agreement No. 101034352. Additional funding was provided by the Research Foundation Flanders (FWO-Vlaanderen) via PhD fellowship 1S35025N to PD, PhD fellowship 1SHH324N to AOS, postdoctoral fellowship 1269122N to E.E. and SBO project MycoMatters (S004825N).

