## Supplementary Materials for "Cultivation mode and carbon source govern biochemical composition and mechanical characteristics of mycelium-based biomaterials of *Trametes versicolor*"


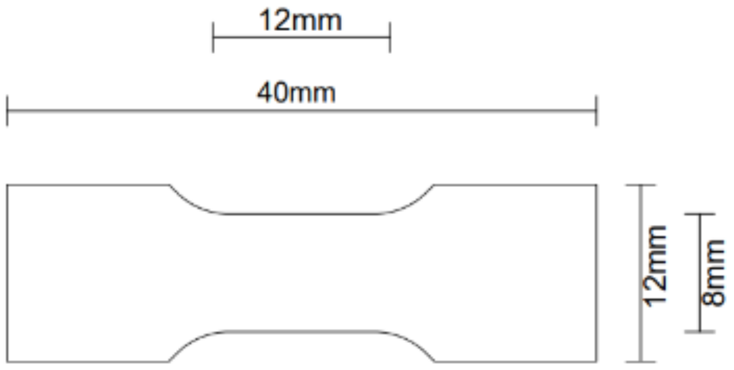


**Supplementary Figure S1**. Schematic illustration and dimensions (mm) of the mechanical test specimen
